# The paroxysmal extreme pain disorder associated Na_V_1.7 variant F1462V enhances evoked but not spontaneous activity in human iPSC-derived sensory neurons

**DOI:** 10.64898/2026.12.08.772214

**Authors:** Kira Werder, Jishi John, Andreas C. Themistocleous, Georgios Baskozos, Jimena Perez-Sanchez, David L. Bennett

## Abstract

Paroxysmal extreme pain disorder (PEPD) is a rare inherited pain disorder caused by gain-of-function variants in SCN9A, encoding the voltage-gated sodium channel Na_V_1.7. PEPD-associated variants are known to impair channel inactivation and increase excitability in heterologous systems and rodent sensory neurons. However, their effects in human sensory neurons have not been studied. Here, we investigated the PEPD-associated F1462V variant using sensory neurons from patient-derived induced pluripotent stem cells (iPSC-SNs) and CRISPR/Cas9-engineered isogenic iPSC lines carrying heterozygous or homozygous F1462V. Knock-in of the inherited erythromelalgia (IEM)-associated NaV1.7 I234T variant to the same isogenic line was used as comparator. F1462V-carrying iPSC-SNs exhibited enhanced sustained repetitive firing in response to current stimulation which was gene-dosage dependent. Spontaneous activity (SA) was not observed in F1462V heterozygotes and homozygotes only displayed a low level of SA. In contrast, iPSC-SNs carrying the IEM-associated Na_V_1.7 I234T variant displayed prominent subthreshold membrane fluctuations and SA. Carbamazepine, an effective treatment for PEPD, reduced excitability and sustained firing in F1462V heterozygous iPSC-SNs. Transcriptomic profiling of F1462V heterozygous iPSC-SNs, showed differential gene expression with enrichment of pathways regulating membrane potential and ion transport. Genes implicated in mechanosensation, including *PIEZO2*, *TRPC5* and *MAF*, were upregulated, with *PIEZO2* showing even greater expression in homozygous F1462V cells. F1462V produces a stimulus-evoked hyperexcitability phenotype in human sensory neurons that parallels the paroxysmal stimulus-evoked features of PEPD. Unlike IEM-associated Na_V_1.7 variants the heterozygous F1462V iPSC-SNs did not demonstrate SA and therefore these Na_V_1.7 channelopathies appear to show distinct excitability phenotypes in an isogenic background.

## 1. Introduction

Paroxysmal extreme pain disorder (PEPD) is a rare autosomal dominant pain disorder which arises from ultra-rare missense variants in the *SCN9A* gene, encoding the voltage-gated sodium channel Na_V_1.7[13; 20; 22]. This channel is highly abundant in sensory neurons, especially nociceptors, located in dorsal root ganglia (DRG) and is important in regulating neuronal excitability[4].

Studies in heterologous expression systems and rodent DRG neurons have provided extensive mechanistic insight about the impact of various PEPD-associated variants [13; 20; 44]. These have revealed disrupted inactivation of Na_V_1.7, leading to persistent and resurgent-like currents, and a depolarising shift in steady-state inactivation. One of these PEPD-associated variants is F1462V, located in the linker region between domains III and IV of Na_V_1.7, within the IFM motif required for channel inactivation[20; 44]. This variant impairs fast inactivation, producing a depolarising shift in its voltage dependence[20; 44]. PEPD clinically manifests as paroxysmal episodes of pain and erythema affecting the perineum, periocular and peri-mandibular regions, often triggered by mechanical stimulation such as chewing or defaecation[8; 22]. Impaired inactivation of the Na_V_1.7 channel may lead to enhanced sensory neuron excitability, as seen in mouse DRG neurons[8; 13] however, the consequences of PEPD-associated variants have not yet been investigated in human sensory neurons.

Other rare monogenic pain disorders that arise from gain-of-function (GOF) mutations in Na_V_1.7, such as inherited erythromelalgia (IEM) differ in the clinical presentation and biophysical mechanisms. In the case of IEM, the pain and erythema particularly affect the distal extremities, and the causal variants impact on channel activation (rather than inactivation)[1; 4; 17]. Human induced pluripotent stem cells (iPSCs) have provided a unique platform to study the relationship between genotype and neuronal excitability in human disorders, including neuropathic pain [24]. Sensory neurons derived from iPSCs (iPSC-SNs) from IEM patients show increased levels of spontaneous activity, which parallels the spontaneous pain events and erythema that occur in patients[5; 14; 27; 28; 33].

In this study, we examined the impact of a PEPD-associated variant F1462V using patient-derived iPSCs which retain the same genetic background of the pathogenic variant, enabling modelling the inherited disorder under near-native genomic conditions[33]. Introducing the specific variant into a healthy iPSC background, for example using gene-editing strategies like CRISPR/Cas9, provides an isogenic condition to study the variant independently of other potential genetic confounders[33]. We have used both complementary approaches here and found that neurons carrying the F1462V variant exhibited increased repetitive firing following current injection, but no changes in spontaneous activity (in contrast to IEM associated variants). This suggests that the variant has an impact on evoked excitability, consistent with the clinical phenotype, where episodes are triggered by mechanical stimulation[8; 22]. We also performed transcriptomic profiling across knock-in F1462V and isogenic control sensory neurons to identify downstream transcriptional changes that may contribute to the disorder. Interestingly, the distinctive mechanosensory *PIEZO2* appeared upregulated in the mutant cell lines. In conclusion, PEPD and IEM associated variants lead to gain of Na_V_1.7 function but have distinct effects on both channel function and sensory neuron excitability.

## 2. Methods

### Patient consent

All participants gave informed consent for this study. The participant with PEPD was recruited as part of the Pain in Peripheral Nerve Lesions study which received ethical approval from the National Research Ethics Committee South Central ethical committee (Reference:18/ SC/0263). The stemBANCC project, which generated control human iPSC lines, received a favourable ethical opinion from the National Research Ethics Committee South Central (Reference:13/SC/0179).

### Generation of hiPSC lines

Healthy control AD2-1 iPSCs (StemBANCC Consortium), hereafter known as HC, were derived from fibroblasts as previously described [12]. To derive the PEPD patient iPSC line (hereafter named PEPDp), a fresh blood sample from the patient was provided to StemTech for peripheral blood mononuclear cell (PBMC) isolation and cryopreservation to obtain erythroblasts, which were reprogrammed by non-integrating Sendai virus using proprietary ReproPlex^TM^ technology (StemTech). Isogenic *SCN9A* F1462V iPSC lines were generated from HC (AD2) iPSCs by iotaSciences (Azenta) using CRISPR/Cas9-mediated genome editing. An isogenic I234T iPSC line associated with IEM was also generated. The *SCN9A* c.4384T>G (pF1462V) substitution was introduced using an sgRNA targeting the sequence 5′-TAAAGATGTCTTGACCTCCA-3′ (PAM: AGG) and a single stranded oligodeoxynucleotide (ssODN) donor template. The *SCN9A* c.701T>C (p.I234T) substitution was introduced using the sequence 5′-AGGCCTGAAGACAATTGTAG-3′ (PAM: GGG). Editing efficiency of the bulk population was assessed by ICE analysis. Individual clones were screened by PCR and sequence analysis to obtain heterozygous F1462V (hereafter named PEPD_het_), homozygous F1462V (hereafter named PEPD_hom_) and heterozygous I234T (hereafter named IEM_I234T_) clones.

To ensure quality control, all lines were subjected to strict checks including the examination of cells for morphology and growth confluence, assessment of post-thaw viability, flow cytometry for pluripotency markers, global screening array karyotyping and mycoplasma testing.

### Differentiation of iPSCs to sensory neurons

iPSCs were thawed, expanded and differentiated following the Chamber’s protocol [6] with modifications [11]. Briefly, cells were passaged using Versene EDTA (ThermoFisher) and plated at high density. Neural induction commenced with the addition of SMAD inhibitors SB431542 (Sigma, 10 μM) and LDN-193189 (Sigma, 100 nM) to KSR base medium (Knockout-DMEM, 15% knockout-serum replacement, 1% Glutamax, 1% nonessential amino acids, 100 μM β-mercaptoethanol, (ThermoFisher)). Three additional small molecules were introduced on day 3 (CHIR99021 (Sigma, 3 μM), SU5402 (Sigma, 10 μM) and DAPT (Sigma, 10 μM). The dual SMAD inhibitors were withdrawn on day 5. The base medium was gradually transitioned to N2/B27 medium (Neurobasal medium, 2% B27 supplement, 1% N2 supplement, 1% Glutamax, (ThermoFisher)) in 25% increments. Glass coverslips were pre-treated with poly-D-lysine (20 μg/ml) and Geltrex (1:100 in Knockout-DMEM) onto which cells were replated on day 11 of the differentiation in N2/B27 medium supplemented with four recombinant growth factors at 25ng/ml (BDNF; ThermoFisher, NT3, NGF, GDNF; Peprotech). CHIR90221 was included for 4 further days. onward. If required, Cytosine β-D-arabinofuranoside (araC, 1-2 μM, Sigma) was included in the medium soon after replating to kill the few non-neuronal dividing cells remaining in the culture. AraC was withdrawn from the medium once a pure neuronal culture was obtained, as judged by the absence of morphologically non-neuronal cells on phase-contrast light microscopy. From day 28, the concentration of all four recombinant growth factors was reduced to 10ng/ml. Phenol-free Matrigel (Corning, 1:500 dilution) was included in all medium changes from day 28 onward. Medium changes were performed twice weekly.

### Immunocytochemistry and confocal imaging

After a maturation period of 50 days in culture, three coverslips of each line (HC, PEPDp, PEPD_het_, PEPD_hom_) were transferred to PBS and fixed in 1% paraformaldehyde for 30 mins and permeabilised with ethanol. Cells were washed in PBS with 0.1% Triton-X and incubated with primary antibodies against BRN3A (1:500) and NF200 (1:1000) in 5% normal goat serum at 4C. Cells were washed PBS with 0.1% Triton-X and incubated with secondary antibodies for 2 h at room temperature, mounted in antifade medium (Vectashield) and sealed with nail polish. Confocal imaging was performed on a Zeiss LSM710 microscope. Overview images were acquired with a 20x objective. Three areas of interest were selected in each coverslip and tiled multichannel images were acquired using a 40x oil objective.

### Patch-clamp electrophysiology

All cell lines were expanded, differentiated and matured in parallel. Cells were plated onto glass coverslips and allowed a maturation period of at least 50 days before electrophysiological recordings were performed. Borosilicate glass capillaries (1.5 mm OD, 0.84 mm ID; World Precision Instruments) were pulled to form patch pipettes of 2-4 MΩ tip resistance (Sutter Instruments) and filled with an internal solution containing (mM): 100 K-gluconate, 28 KCl, 1 MgCl_2_, 5 Mg-ATP, 10 Hepes, 0.5 EGTA; pH was adjusted to 7.3 with KOH and osmolarity adjusted to 305-310 mOsm. Cells were transferred to a chamber constantly perfused with a physiological extracellular solution containing (mM): 140 NaCl, 4.7 KCl, 2.5 CaCl_2_, 1.2 MgCl_2_, 10 Hepes, 10 glucose; pH was adjusted to 7.4 with NaOH and osmolarity set at 310-315 mOsm. Cells were visualised with an Olympus microscope. Cell-attached recordings were obtained at 32°C, using an Axopatch 200B amplifier and Digidata 1440 acquisition system (Molecular Devices). The spontaneous activity of each cell was recorded for 5-10 mins. A spontaneously active cell was defined as firing at least one action potential (AP) in 5 mins. At the end of the recording, the cell membrane was ruptured through application of brief suction to achieve whole-cell configuration. Resting membrane potential (RMP) was measured in bridge mode (I = 0). Subthreshold membrane fluctuations (SFs) were measured in I=0 from the mean RMP to the maximum depolarisation in a section of recording (3 sec)[16]. In current clamp mode, neurons were held at -60 mV (considering a liquid junction potential of -13 mV). Input resistance (R_IN_) was derived by measuring the membrane deflection caused by a 20 pA current step. Rheobase was determined by applying 50 ms depolarising currents of increasing steps of 25 pA until AP generation. Repetitive firing was assessed by applying a long depolarising pulse (500 ms) of increasing steps of 50 pA. Data were sampled at 20 kHz and low-pass filtered at 5 kHz. All data were analysed by Clampfit 10 software (Molecular Devices).

### Bulk RNA-sequencing

#### RNA extraction

All cell lines were expanded and differentiated as stated above. Instead of being replated, neurons were maintained in 6-well plates for a 63-day maturation period. On day 63, cells were washed with 1 ml PSB, lysed in 300 μl lysis buffer (Buffer RLT; Qiagen), transferred to chilled Eppendorf tubes and snap frozen. Cells were stored at -80C until use. Once all samples were collected (three per cell line), RNA was extracted using the RNeasy Mini kit (Qiagen). Purity and concentration were assessed via NanoDrop (ThermoFisher), and RNA was stored in distilled water at -80C. Bulk RNA was performed by Azenta (NGS.Europe) in an Illumina NovaSeq sequencing platform with a read length of 2x150 bp (paired end) at a sequencing depth of 29.7 million read pairs per sample.

#### Quality control

Raw sequencing reads were subjected to quality control using FastQC/MultiQC, assessing yield, number and percentage of duplicate reads, Phred quality score per sequence, the GC content, length distribution, and overrepresenting or adapter contaminations. All sequenced libraries met standard quality thresholds, suitable for downstream analyses.

Reads were mapped to the GRCh38 human genome using the STAR aligner programme[15] with standard encode options, and gene counts were determined using HTSeq[2]. The fraction of uniquely mapped reads across samples was excellent, median = 97.3% across samples. Gene ontology (GO) analyses were performed using the Goseq package[43] in R. A probability weighting function was used to model gene length bias for the GO analysis, and the background was considered as all genes expressed with more than 20 counts in at least 50% of the samples. Significantly regulated genes consisted of genes with a false-discovery rate (FDR) < 0.5.

### Data analysis and statistics

All data were tested for normality using a D’Agostino-Pearson normality test and the appropriate parametric or non-parametric statistical tests were used accordingly. For electrophysiological data, n equals number of cells. All data is represented as mean ± standard mean error (SEM) unless otherwise stated. Statistical significance is represented as follows * P<0.05, ** P<0.01, *** P<0.001, **** P<0.0001. GraphPad 10 and RStudio were used to perform statistical tests and graph data. Affinity Designer was used to create schematics and figure layout.

## 3. Results

### Case presentation

The participant was age 25 years at the time of recruitment. She had been born by emergency caesarean section and exhibited episodes of non-epileptic seizures with anoxia and asystole since the first weeks of life. She was extensively investigated (including electroencephalogram (EEG) which showed no evidence of epileptiform activity) and ultimately a diagnosis of PEPD (below) was made.

During childhood, she exhibited episodes of harlequin colour change. She also developed episodes of erythema and swelling of the legs, and severe pain particularly localised to the perineum, abdomen and face. Episodes are commonly triggered by eating, and perineal stimulation, such as defecation. She can still experience pain episodes up to ten times per day usually lasting several minutes and she would rate these as 8 to 10 out of 10 on a numerical pain rating scale. The severity of the condition is such that she requires nursing support at home. There was no family history of the condition.

She was diagnosed with PEPD at the age of 4 years. Sequencing of the *SCN9A* gene confirmed a TTT to GTT change (4384T>G) resulting in a Phe1462Val shift (F1462V; **Fig. 1**) in the participant. This was a *de novo* variant as the parents did not show this genetic change. The variant has been previously associated with PEPD and is located within the linker region between domains III and IV of the *SCN9A* gene, within the conserved IFM motif of fast inactivation among all Na_V_ isoforms [20; 44].

**Figure 1.**
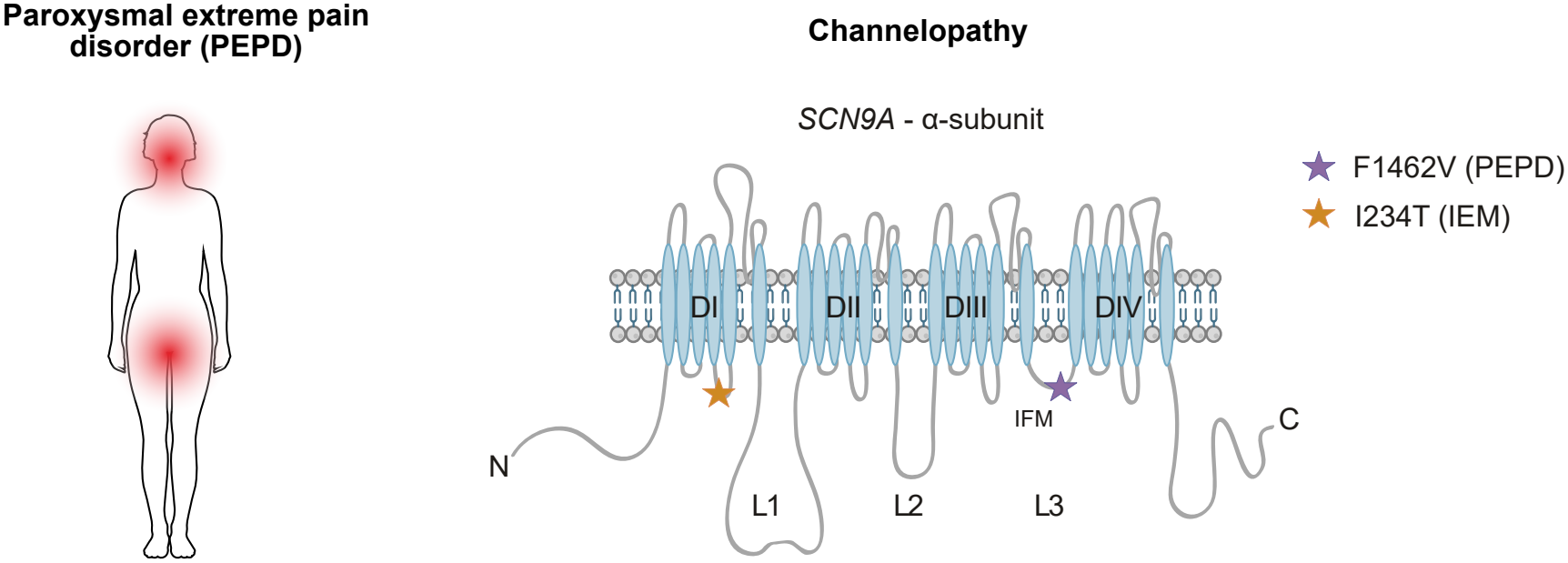
Clinical presentation and localisation in the *SCN3A* gene of the PEPD-associated variant F1462V. Schematic of patients with PEPD exhibit pain episodes in rectal, ocular, and mandibular regions, often triggered by mechanical stimulation (*left*). Illustration of the point variant (F1462V; purple) located between domains III and IV of Na_V_1.7, within the IFM motif required for channel inactivation. For comparison, another gain-of-function variant (I234T; orange) associated with IEM is located within a linker region in domain I of the channel [1; 20].

Her current analgesic medication includes pregabalin (300 mg three times a day), nortriptyline (50mg at night) and carbamazepine (800mg am, 800mg lunch time and 900 mg at night). She uses nitrous oxide inhalation for pain crises. Carbamazepine treatment (a sodium channel inhibitor) has provided the greatest relief, reducing the frequency of major episodes, in line with previous reports of its efficacy in PEPD [20; 42; 44].

### Successful differentiation of novel hiPSC-derived sensory neurons carrying a variant associated with PEPD

To explore the effect of the F1462V variant in human sensory neurons, blood samples from the patient were obtained to derive iPSCs (PEPDp). The same F1462V variant was also introduced in a wild-type, healthy control cell line (HC), to exclude the influence of polygenic differences associated with the patient genetic background. This also enabled us to examine gene dosage effects, by introducing this variant in a heterozygous (PEPD_het_) as well as homozygous (PEPD_hom_) fashion. To compare the impact of distinct Na_V_1.7 variants in an allelic series, we also introduced an IEM variant (I234T) [1; 40], which causes a large hyperpolarising shift in the voltage dependence of activation, into the same control line.

All iPSC lines carrying *SCN9A* variants (PEPDp, PEPD_het_, PEPD_hom_ and IEM_I234T_), as well as a control line (HC) were differentiated into SNs in parallel (**Table 1**), according to previously described protocols [6; 11]. To confirm successful differentiation of iPSC-SNs, we performed immunocytochemistry on coverslip-plated neurons (**Fig. 2A-C**). Neurons grew extensive neurites during a maturation period of at least 50 days and showed similar expression of sensory neuron transcription factor BRN3A and neurofilament NF200 across all cell lines (**Fig. 2A-C**), showing successful differentiation into sensory neurons.

**Figure 2.**
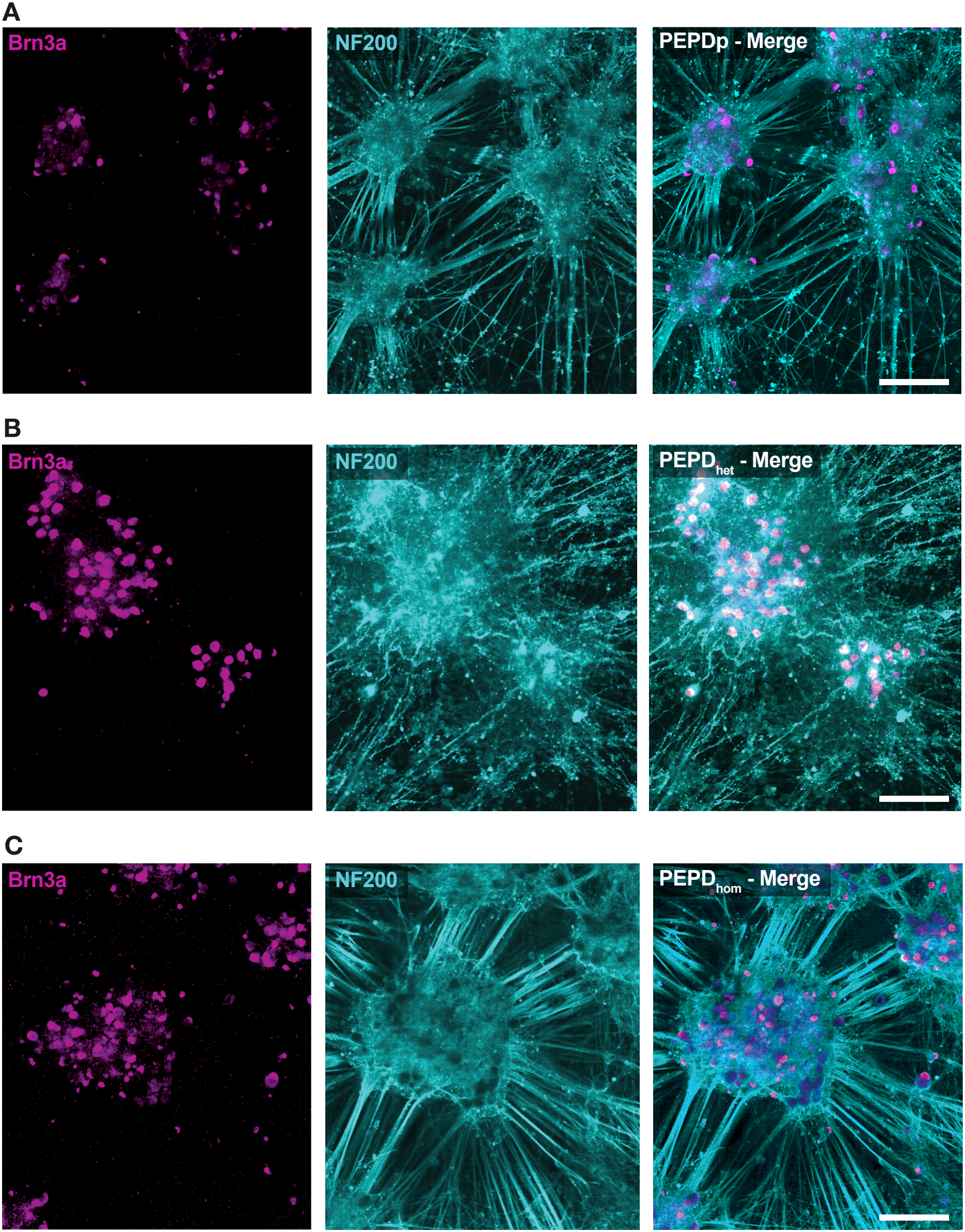
Differentiation of novel hiPS cell lines into sensory neurons with a PEPD-associated variant F1462V. (**A-C**) Representative images showing differentiated and matured hiPSC-derived sensory neurons from a PEPD patient (PEPDp; **A**), heterozygous F1462V knock-in (PEPD_het_; **B**) and homozygous F1462V knock-in (PEPD_hom_; **C**) labelled with the neuronal marker NF200 (cyan) and the sensory neuron marker BRN3A (purple). Scale bar: 100 μm.

**Table 1.** Human iPSC lines.

| **Name** | **Description** | **Full name** | **Sex** | **Age** |
|---|---|---|---|---|
| HC | Healthy control | STBCi321-A (AD2) | M | 51 |
| PEPDp | F1462V patient |  | F | 25 |
| IEM<sub>I234T</sub> | I234T knock-in | Based on STBCi321-A | M |  |
| PEPD<sub>het</sub> | F1462V knock-in | Based on STBCi321-A | M |  |
| PEPD<sub>hom</sub> | F1462V knock-in | Based on STBCi321-A | M |  |

### Human-derived sensory neurons carrying a PEPD-associated variant showed increased rates of sustained firing

Sensory neurons (SNs) derived from IEM patients exhibit high levels of spontaneous activity [5; 28]. To assess spontaneous activity (SA) in cells carrying a PEPD-associated variant F1462V, we recorded iPSC-SNs in cell-attached configuration [28]. The proportion of cells that exhibited SA was similar between HC, PEPDp and PEPD_het_ lines (**Fig. 3A-B**). PEPD_hom_ cells exhibited a larger proportion of spontaneously active cells, although the rate of SA was not higher than HC cells (**Fig. 3C**). In contrast, most of the cells carrying an I234T variant associated with IEM in patients (IEM_I234T_) [1] showed very high rates of SA (**Fig. 3B-C**). This suggests that an F1462V variant does not produce a spontaneously active phenotype.

**Figure 3.**
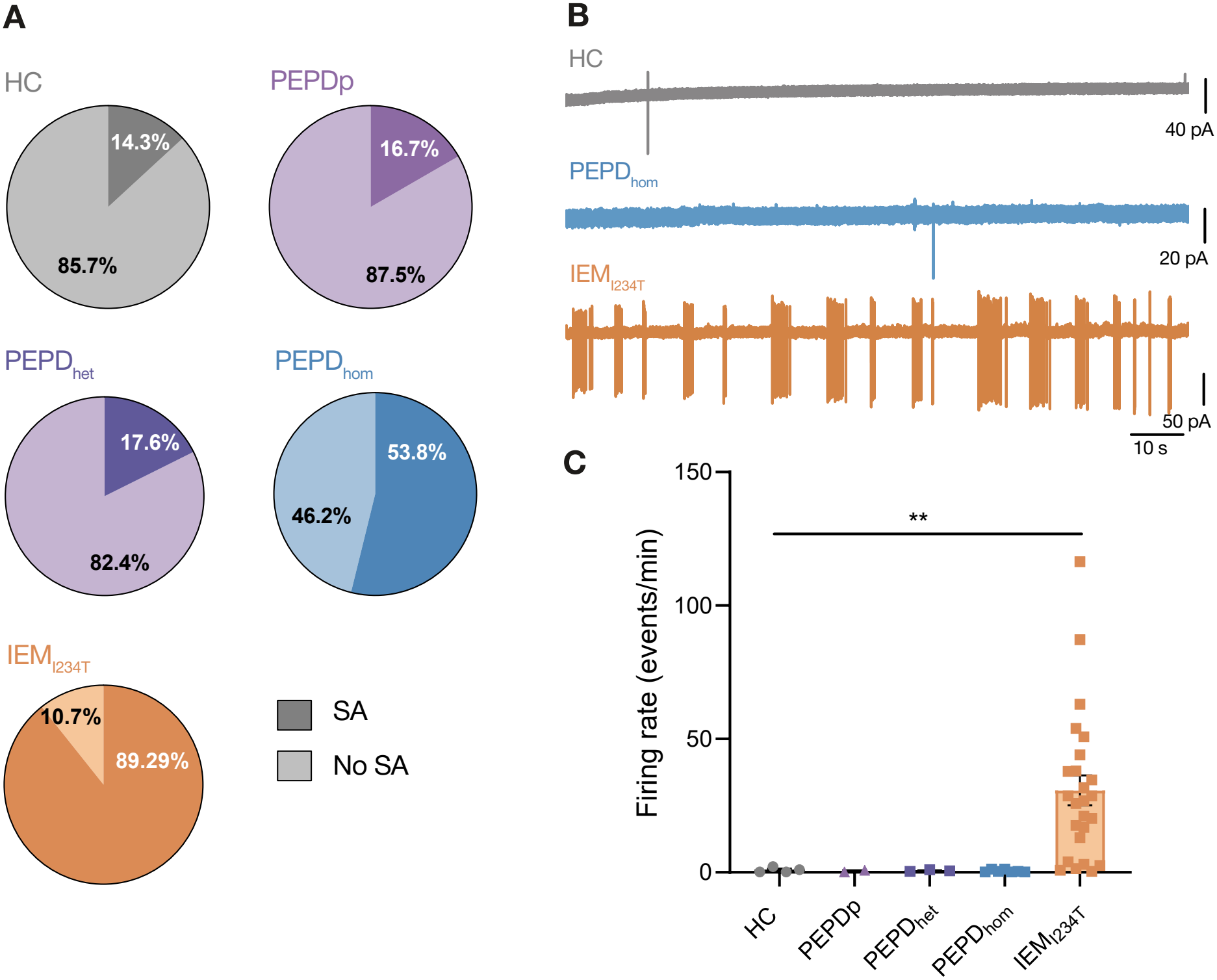
The impact of F1462V variant on SA of mature hiPSC-derived SNs. (**A**) Proportion of spontaneously active neurons across control and F1462V-carrying cell lines recorded in cell attached configuration. (**B**) Representative traces of cell attached recordings in healthy control (HC; grey) and a homozygous F1462V knock-in (PEPD_hom_; blue) cell lines. A representative trace from a heterozygous I234T knock-in variant (IEM_I234T_; orange), associated with IEM, is also showed for comparison. (**C**) Quantification of the rate of SA across all cell lines. Data are expressed as mean ± SEM. Ordinary one-way ANOVA with Tukey’s *post hoc*.

After cells were recorded in cell-attached configuration, whole-cell patch clamp recordings were obtained. No differences in resting membrane potential (RMP) were observed across all cell lines (**Fig. 4A**). In these same voltage traces, we found bigger subthreshold fluctuations (SFs) in IEM_I234T_ cells, but not in cells containing the PEPD variant F1462V (**Fig. 4B-C**). Large SFs were only seen in cells with high levels of spontaneous activity (**Fig. 4D**), as has been reported previously [16; 26].

**Figure 4.**
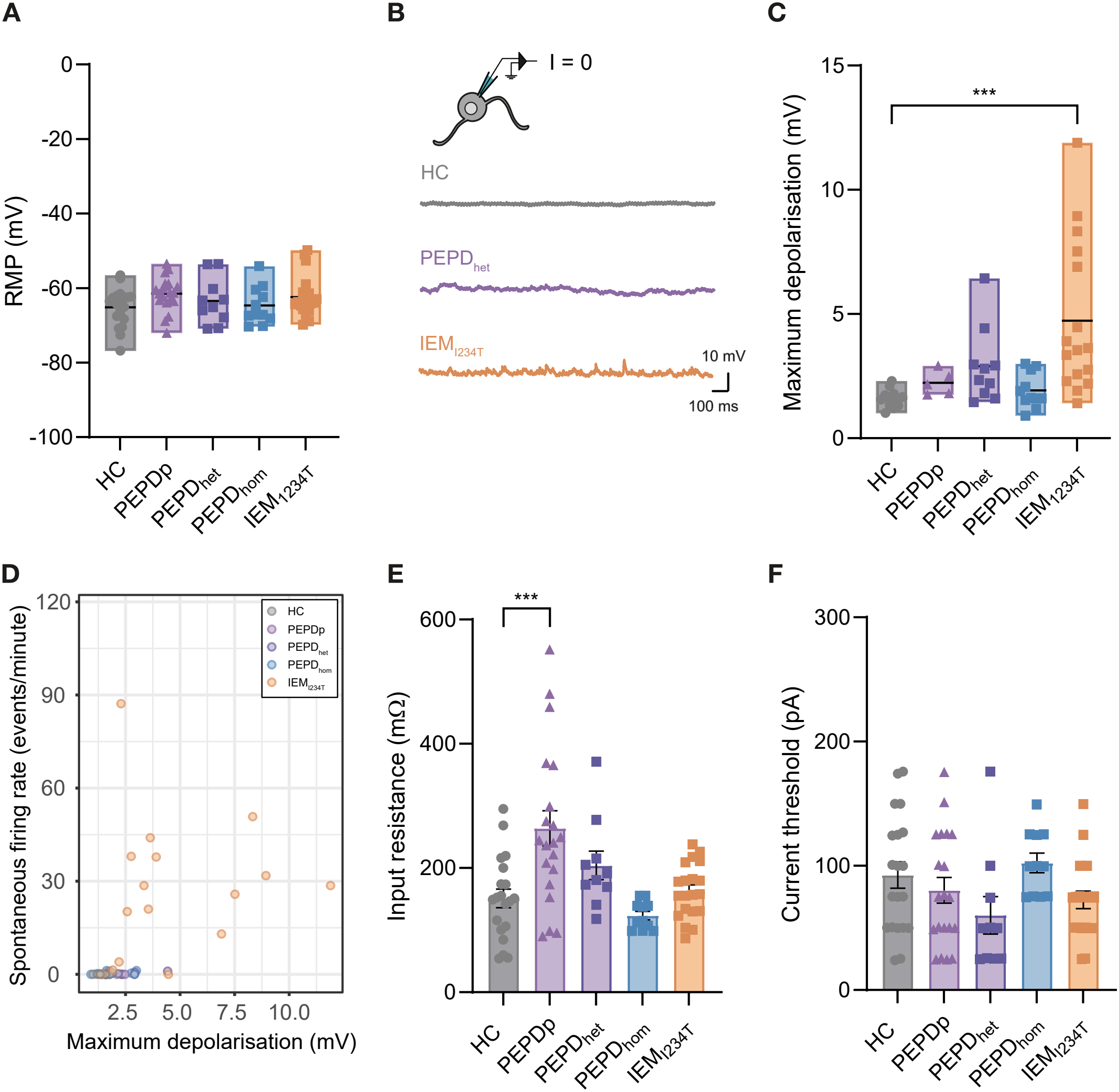
Characterisation of electrophysiological properties of F1462V variant. (**A**) Quantification of resting membrane potential (RMP). (**B**) Voltage traces at I =0 obtained from HC (grey), PEPD_het_ (purple) and IEM_I234T_ (orange) cells showing SFs in IEM_I234T_. (**C**) Quantification of SFs as maximum depolarisations from the mean RMP. (**D**) Relationship between the magnitude of SFs and the rate of SA across all cell lines. (**E-F**) Quantification of input resistance (**E**) and rheobase (**F**) across all cell lines. All data are expressed as mean ± SEM. Ordinary one-way ANOVA with Tukey’s *post hoc*.

To assess neuronal excitability, we applied hyperpolarising and depolarising current steps to measure input resistance and rheobase, respectively (**Fig. 4E-F**). We found that input resistance was higher in the PEPDp cell line compared to HC cells, but not in the engineered mutant lines (**Fig. 4E**), nor did we see any differences in the amount of current required to fire APs (Rheobase –**Fig. 4F**).

Importantly, neurons carrying the F1462V variant were able to maintain high rates of sustained firing, even at the highest current pulses, compared to control cells (**Fig. 5A-B**). Application of square current steps revealed that F1462V-carrying cell lines fired persistently throughout all current steps (**Fig. 5B**). Application of ramped stimuli also showed more events in cells carrying the F1462V variant, especially in the PEPD_hom_ line at 100 ms, 500 ms and 1000 ms ramp durations (**Fig. S1A-D**).

**Figure 5.**
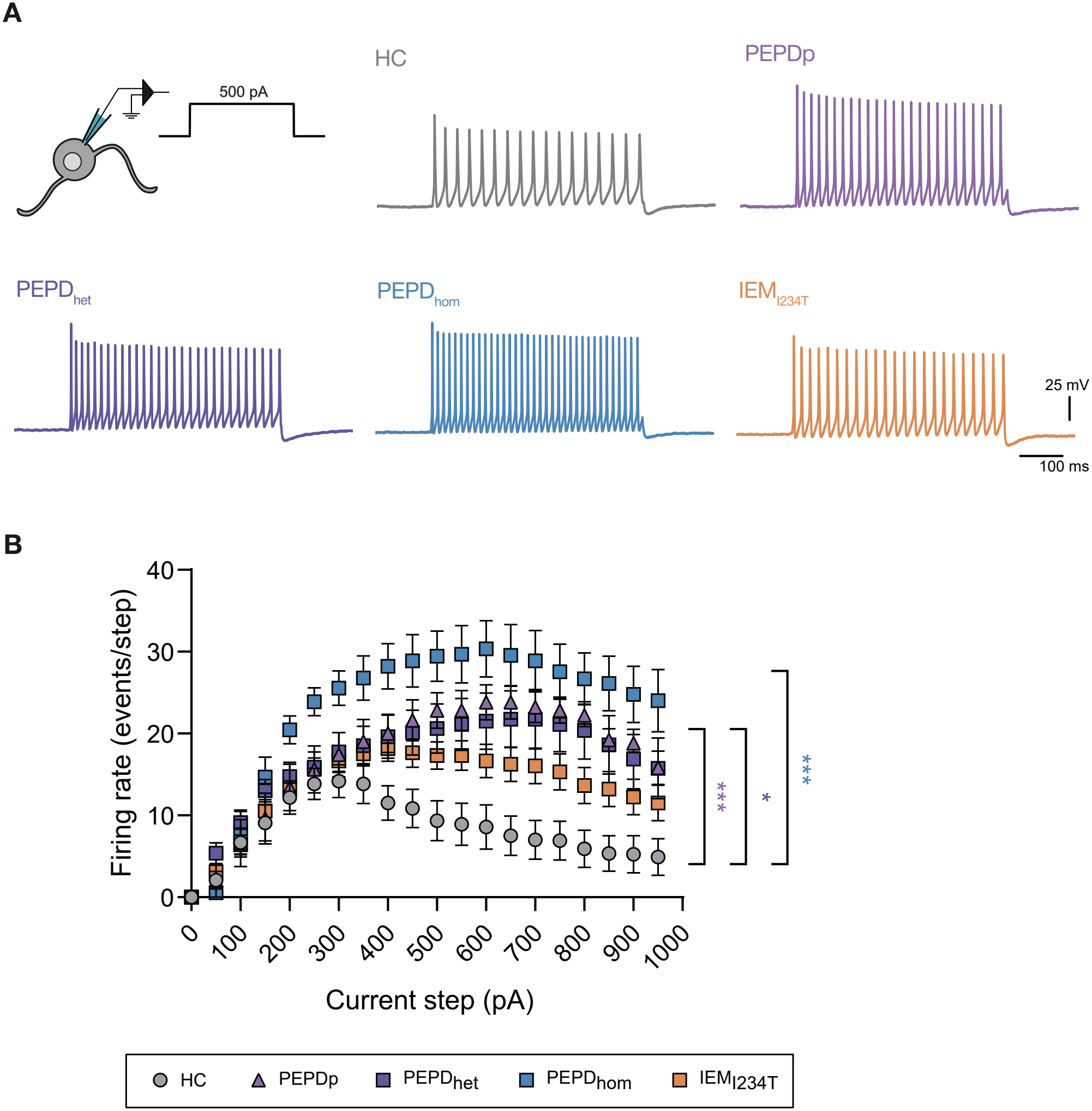
F1462V variants produce hyperexcitability in hiPSC-SNs. (**A**) Representative traces showing firing of action potentials (APs) evoked by square current steps (500 ms) across cell lines. Inset at the top shows the current injection. (**B**) Quantification of the number of APs with increasing current pulses across cell lines. Data are expressed as mean ± SEM. Mixed effects model with Dunnett’s *post hoc*.

Treatment with carbamazepine is one of the most effective current treatments in PEPD patients [20; 22; 35], including the patient reported here. We therefore tested whether carbamazepine administration was effective in normalising neuronal excitability in PEPD_het_ cells. We found that carbamazepine (30 μM) had no effect on RMP, compared to vehicle (**Fig. 6A**). However, we saw a decrease in input resistance (**Fig. 6B**), accompanied by an increase in rheobase (**Fig. 6C**), suggesting that carbamazepine treatment can reduce neuronal excitability in these cells. Furthermore, we saw that PEPD_het_ cells did not maintain sustained firing after carbamazepine treatment (**Fig. 6D-E**). Importantly, carbamazepine did not abolish firing altogether but reduced the hyperexcitability profile associated with an F1462V variant.

**Figure 6.**
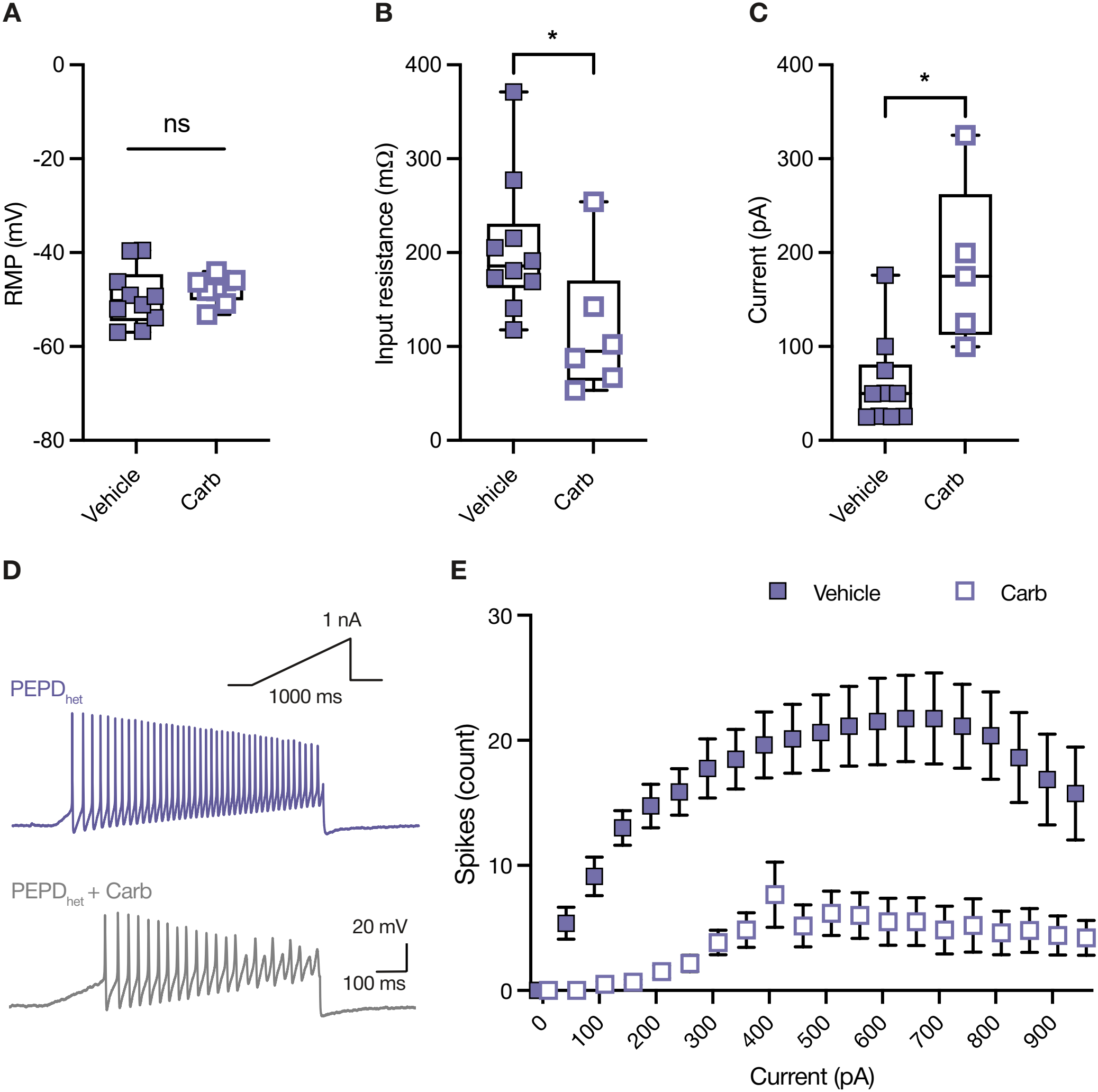
Carbamazepine treatment restores normal excitability in F1462V-carrying cells. (**A-C**) Quantification of resting membrane potential (RMP; **A**), input resistance (**B**) and rheobase (**C**) in heterozygous F1462V knock-in (PEPD_het_; filled squares) cell line in vehicle and in the presence of carbamazepine (Carb; open squares). (**D**) Representative traces from PEPD_het_ cells showing firing of action potentials (APs) evoked by ramped current stimulation in vehicle and after Carb treatment. Inset shows the current injection. (**E**) Quantification of the number of APs with increasing current pulses in vehicle (filled squares) and after Carb treatment (open squares). Data are expressed as mean ± SEM. Mixed effects model with Dunnett’s *post hoc*.

### Molecular profiling of F1462V carrying cell lines revealed altered expression of genes linked to mechanosensation in human iPSC-derived sensory neurons

Given the notable electrophysiological phenotype of the PEPD-associated variant, we performed bulk RNA-sequencing on iPSC lines carrying the knock-in F1462V variant, compared to their isogenic control cell line, to define their molecular profile. Principal component analysis (PCA) revealed a clear separation between these lines, where the effect of the variant was distributed along the trajectory on PC1 (**Fig. 7A**). As expected, PEPD_hom_ cells revealed a unique profile with the most separation along PC1 (**Fig. 7A**).

**Figure 7.**
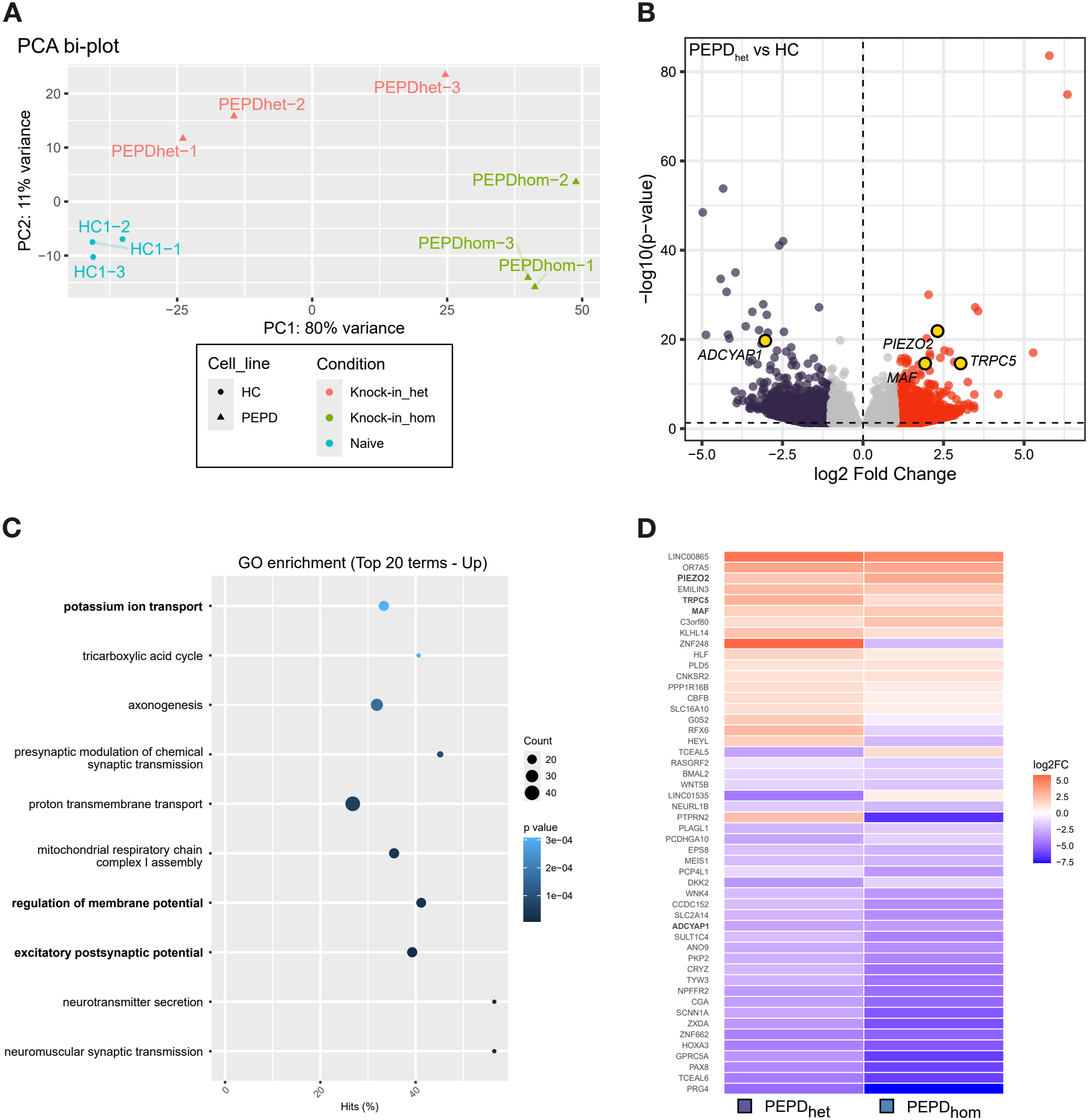
Transcriptomic profiling of a PEPD-associated variant F1462V. (**A**) Principal component analysis (PCA) of gene expression from a heterozygous F1462V knock-in (PEPD_het_) and homozygous F1462V knock-in (PEPD_hom_) and a NaV1.7 wild-type isogenic control (HC) (3 replicates each). (**B**) Volcano plot showing differential gene expression (DEG) analysis of PEPD_het_ compared to its isogenic control HC. Significantly expressed genes (p < 0.05) are coloured (|log2FC| > 1: *purple*; |log2FC| < 1: *pink*). (**C**) Gene ontology (GO) terms comparing upregulated gene expression in PEPD_het_ compared to HC. (**D**) Heatmap showing DEGs shared between PEPD_het_ vs. HC and PEPD_hom_ vs. HC.

We then assessed the effect of the F1462V variant, comparing PEPD_het_ with its isogenic control HC (**Fig. 7B**). We found a total of 6719 differentially expressed genes (DEGs), of which 3137 were upregulated and 3582 were downregulated (**Fig. 7B**). Gene ontology (GO) enrichment of upregulated genes revealed strong enrichment for potassium ion transport, regulation of the membrane potential and excitatory postsynaptic potentials (**Fig. 7C**). Genes associated with excitability in sensory neurons were upregulated (*TRPC5*), as well as regulation of neurotransmitter levels (*PTPRN2*). Furthermore, the mechanosensory channel *PIEZO2* was also upregulated (**Fig. 7B**). On the other hand, downregulated genes revealed strong enrichment for cell adhesion and migration (**Fig. S2**). Other genes commonly expressed in sensory neurons were not differentially expressed.

To assess whether two copies of the F1462V variant had a summation effect on the transcriptomic profile, we looked at DEGs that were common in PEPD_het_ and PEPD_hom_ cell lines compared to HC (**Fig. 7D**). Interestingly, this comparison also highlighted *PIEZO2* as one of the most significantly expressed genes with a larger upregulation in the PEPD_hom_ cells (log2FC = 2.31 vs 3.37). Other DEGs that change in the same direction in PEPD_het_ and PEPD_hom_ cell lines were *TRPC5* (log2FC = 3.03 vs 1.42) and *MAF* genes (log2FC = 1.93 vs. 2.18), as well as *ADCYAP1* which was further downregulated in the PEPD_hom_ cell line (log2FC = -3.03 vs. -3.30).

## 4. Discussion

In this study, we characterised both patient and knock-in iPSC-SN lines carrying the ultra-rare F1462V variant associated with PEPD. While PEPD-associated variants and their impact on Na_V_1.7 channel function have been studied in heterologous expression systems and rodent DRG neurons [13; 20; 36], this is the first report of the effect of these variants on the excitability of human sensory neurons.

The development of human-derived SNs represents a significant advance in modelling Na_V_1.7 channelopathies *in vitro*, as these cells recapitulate not only the electrophysiological properties of patient-derived SNs, but also their pharmacological response [5; 12; 19; 23; 28]. GOF variants in *SCN9A* produce distinctive electrophysiological phenotypes which are associated with the underlying clinical presentation [8; 17; 18; 21]. For example, variants that enhance the activation of the channel are associated with IEM, which is characterised by burning pain and erythema in the extremities [4; 14], whereas variants that impair channel inactivation are associated with PEPD, which is characterised by painful episodes in rectal, periocular and perimandibular regions [4; 10]. The participant described here with the F1462V variant presented with the typical phenotype of PEPD including non-epileptic tonic seizures and autonomic dysfunction in childhood and episodes of severe perineal pain and flare. We found that iPSC-SNs carrying the F1462V variant showed higher levels of sustained firing upon current stimulation, but there was no increase in spontaneous activity (SA) when present in heterozygosity, which is sufficient for the clinical phenotype. We did find an increased proportion of SA in cells homozygous for the F1462V variant, but even in this case, the firing rate in spontaneously active neurons was not increased. These findings provide an electrophysiological correlate of the clinical features of PEPD observed in patients, where painful episodes are paroxysmal and often triggered by mechanical stimulation. This is an important consideration if screening the impact of pharmacological agents on the excitability phenotype.

The relationship between the cellular and clinical phenotypes was further supported by the response to carbamazepine. Carbamazepine is a non-selective sodium channel blocker that preferentially supresses persistent sodium currents, including those induced by PEPD-associated variants [20]. Carbamazepine administration is currently one of the most effective treatments in PEPD patients[20; 22; 35] and indeed the participant we describe here had a clinical response to carbamazepine. We found that sustained firing observed in F1462V-carrying cells could be reduced by carbamazepine administration. This highlights the potential to use iPSC-SNs to model the electrophysiological impact of rare painful channelopathies, but also their response to treatment.

The presence of the F1462V variant in homozygosity produced an exaggerated phenotype. PEPD Na_V_1.7 variants are ultra-rare and the presence of a homozygous variant in a patient has never been reported. This does however demonstrate dose-dependent effects of this allele. We also took the opportunity to compare the impact of the F1462V Na_V_1.7 variant to the I234T Na_V_1.7 variant (associated with IEM) on the excitability of iPSC-SNs. I234T has previously been shown to have a marked impact on the biophysical properties of Na_V_1.7 resulting in a large hyperpolarising shift in the voltage-dependence of activation, slowed deactivation and enhanced responses to slow ramp depolarizations [1; 40]. This variant occurs in a hot-spot for other IEM variants: the S4-5 linker which couples voltage sensor movements to pore opening and structural studies show that newly formed hydrogen bonds stabilize the activated state and promote hyperexcitability [1; 40]. We found much higher levels of spontaneous activity in I234T Na_V_1.7 versus F1462V Na_V_1.7. Subthreshold membrane fluctuations (SFs) have been noted as a further marker of hyper-excitability and correlate of spontaneous activity and indeed we observed these in I234T NaV1.7 but not F1462V Na_V_1.7 iPSC-SNs[16; 26]. Large SFs were only seen in cells with high levels of spontaneous activity. Previous reports across a range of IEM variants studied in human iPSC-SNs, including F1449V, S241T, I848T, V400M and SCN3B, a variant in the β3-subunit of voltage gated sodium channels, have shown that they result in increased spontaneous activity [5; 16; 28]. This electrophysiological phenotype would be compatible with the distinct clinical features of IEM, where patients report high levels of ongoing pain and although additional exacerbations may be triggered (e.g. by warmth), they do not report prolonged periods of being pain free. One strength of our approach is that we have studied the impact of PEPD-associated F1462V and IEM-associated I234T variants in the same isogenic background enabling us to directly compare the excitability changes in these clinically distinct Na_V_1.7 channelopathies.

It is intriguing and still unexplained as to how a distinct set of GOF variants can give rise to such different clinical phenotypes in terms of pain distribution and temporal profile when comparing PEPD and IEM. Broadly, the biophysical effects of these variants are distinct, although there are rare examples, such as A1632E that can have a mixed clinical phenotype of IEM and PEPD, which seem indeed to correspond with channel function [18]. Our findings on the impact of these variants on evoked versus spontaneous activity suggest that IEM and PEPD have distinct neuronal excitability phenotypes that may be informative to their temporal profile (paroxysmal vs spontaneous pain). Yet, this does not explain the differences in spatial distribution, where PEPD impacts on nociceptors innervating proximal regions and IEM the distal extremities. One hypothesis is that this could reflect distinct populations of nociceptors affected (cutaneous versus visceral). Therefore, a caveat of our findings is that iPSC-SNs do not represent the full spectrum of distinct nociceptor populations [24; 37]. On the other hand, this could reflect how distinct biophysical changes in Na_V_1.7 channel function differentially impact on other ion channels, or other associated proteins, involved in electrogenesis within nociceptors, and indeed within different neuronal compartments [30; 38].

We used RNAseq to determine the impact of the F1462V variant on gene expression and gain insight into the potential molecular mechanisms that underlie the clinical phenotype in PEPD patients. Comparison of iPSC-SNs carrying the F1462V variant with their isogenic control showed several recurring themes, including those involved in potassium ion transport and regulation of membrane potential. Interestingly, when looking at specific genes, several DEGs were involved in mechanosensation. We found the mechanosensitive channel, *PIEZO2*, was upregulated in heterozygous F1462V-carrying cells, and further upregulated in homozygous cells. PIEZO2 is a major sensory neuron mechanotransducer [9; 29; 41], and is important in the development of mechanical pain [25; 32; 34]. *TRPC5* and *MAF*, which have also been linked to mechanosensation and development of mechanical hypersensitivity [31; 39; 45], were also upregulated in heterozygous and homozygous F1462V cells. Conversely, *ADCYAP1* was downregulated in F1462V-carrying cells in a dose-dependent manner. Decreased ADCYAP1 expression in DRG neurons has previously been associated with increased mechanical pain and dynamic allodynia [3; 7]. Taken together, these findings identify a transcriptional signature associated with mechanosensation in F1462V-carrying cells in a dose-dependent manner. This is particularly interesting given that mechanical stimuli are common triggers for painful episodes in PEPD patients.

There are some limitations to consider. We have previously used HC cells as a control cell line due to its favourable QC results [12; 28], and we selected it to introduce the *SCN9A* variants (F1462V and I234T). Therefore, HC provides an ideal isogenic control for the engineered lines to compare the impact of distinct variants. However, HC originated from a male donor, whereas the PEPD patient reported here was female (Table 1). Reassuringly, PEPDp and PEPD_het_ cells showed similar changes in excitability. However, future work could include the corrected patient line to the wild-type channel, for a better comparison for the PEPDp cell line. This has recently been elegantly undertaken in iPSC-SNs from a pedigree with IEM phenotype associated with the variant A1632G [33]. Correction of the variant reversed pathological hyperexcitability, whereas introduction of the same variant into a control line generated hyperexcitability [33].

In summary, we found that the PEPD-associated variant F1462V results in a hyperexcitability phenotype in iPSC-SNs, manifesting as an enhanced repetitive firing profile in response to stimulation, but not spontaneous activity (which contrasts with IEM). The enhanced repetitive firing could be reversed by carbamazepine, a drug which also showed clinical efficacy. Finally, the molecular profiling revealed increased expression of several genes implicated in mechanosensation. These findings emphasise the utility of using iPSC-SNs in revealing clinically relevant excitability phenotypes that may also be used to assess treatment response.

