## Supplementary Information for "The paroxysmal extreme pain disorder associated Na_V_1.7 variant F1462V enhances evoked but not spontaneous activity in human iPSC-derived sensory neurons"

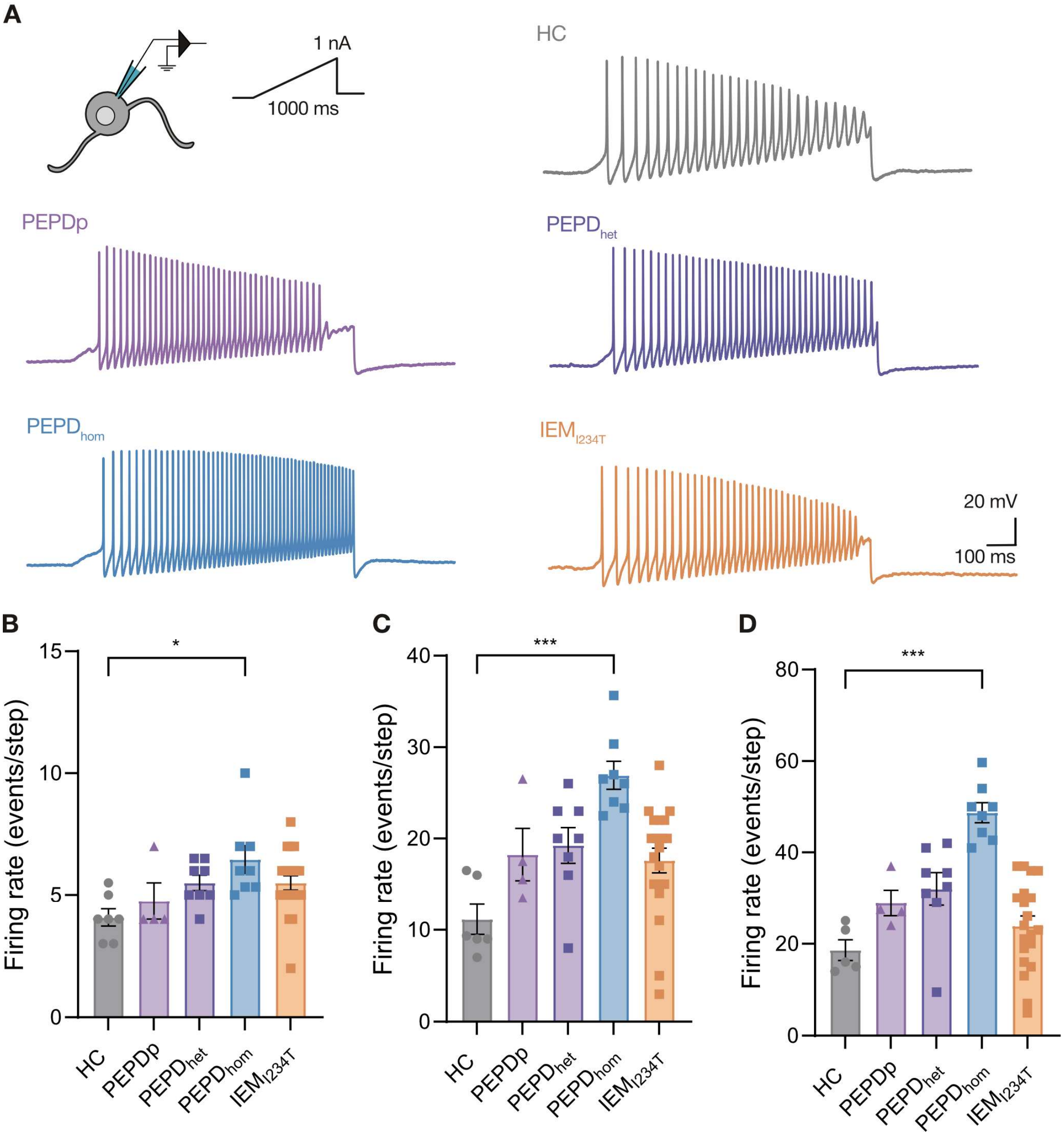



**Supplemental Figure 1.** Sustained firing of hiPSC-SNs from a PEPD-associated variant F1462V. (**A**) Representative traces from a NaV1.7 wild-type (HC), a patient carrying F1462V (PEPDp), heterozygous F1462V knock-in ($PEPD_{het}$), homozygous F1462V knock-in ($PEPD_{hom}$), and heterozygous I234T knock-in ($IEM_{I234T}$) hiPSC-SNs showing generation of action potentials evoked by a sustained ramped current stimulation. Inset shows the current injection. (**B-D**) Quantification of firing rate after application of ramped stimuli of 100 ms (**B**), 500 ms (**C**) and 1000 ms (**D**) durations. Data are expressed as mean ± SEM. Ordinary one-way ANOVA with Tukey’s *post hoc*.

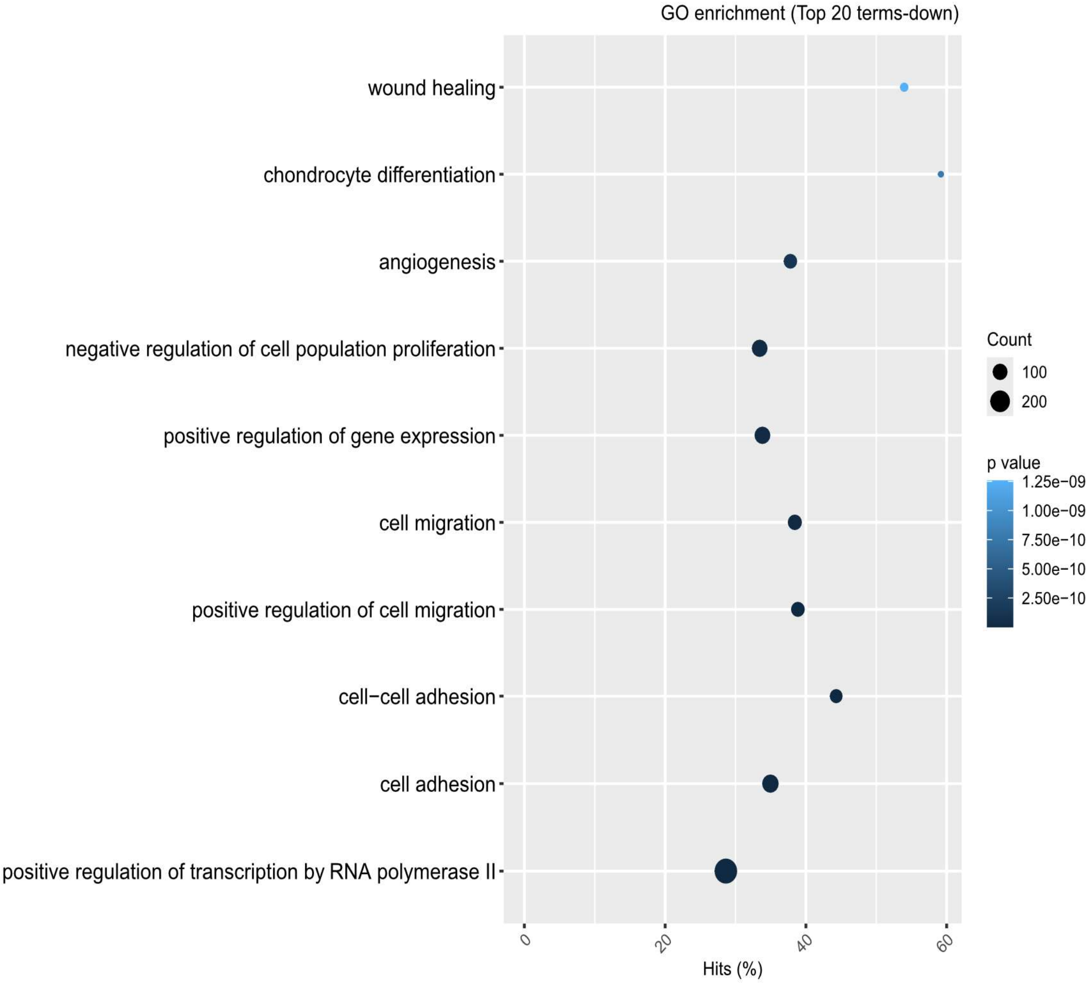


**Supplemental Figure 2.** Gene ontology (GO) terms comparing downregulated gene expression in $PEPD_{het}$ compared to HC.
